# Native mass spectrometry reveals conformational selectivity of a small molecule designed to target a folding intermediate of the cellular prion protein

**DOI:** 10.64898/2026.12.10.772811

**Authors:** Carlo Santambrogio, Nicole Innocenti, Annarita Zanon, Jesús R. Requena, Ines Mancini, Andrea Astolfi, Maria Letizia Barreca, Pietro Faccioli, Emiliano Biasini, Rita Grandori

**Affiliations:** Department of Biotechnology and Biosciences, University of Milano-Bicocca, Milan, 20126, Italy; Dulbecco Telethon Laboratory of Prions & Amyloids, Department of Cellular, Computational and Integrative Biology (CIBIO), University of Trento, Via Sommarive 9, Trento, 38123, Italy; Department of Cellular, Computational and Integrative Biology (CIBIO), University of Trento, Via Sommarive 9, Trento, 38121, Italy; Department of Biomedical Sciences, University of Padova, Viale G. Colombo 3, Padova, 35121, Italy; CIMUS Biomedical Research Institute and Department of Medical Sciences, University of Santiago de Compostela-IDIS, Santiago de Compostela, 15782, Spain; Bioorganic Chemistry Laboratory, Department of Physics, University of Trento, via Sommarive 14, I-38123, Povo, Trento, Italy; Department of Pharmaceutical Sciences, University of Perugia, 06123 Perugia, (Italy); Physics Department, University of Milano-Bicocca, Piazza della Scienza 2/A, Milan, 20126, Italy; INFN, Piazza della Scienza 3 Milan, 20126, Italy; Institute for Advanced Simulations, Forschungszentrum Juelich, 52428, Juelich, Germany

**Keywords:** Prion disease, Protein folding, Mass spectrometry, Ligand-binding protein, Proteostasis

## Abstract

Targeting protein folding intermediates represents an emerging strategy to modulate protein homeostasis. The cellular prion protein (PrP) exemplifies a challenging therapeutic target, due to the lack of effective ligands for its native state. Recent studies have identified small molecules, including a compound named SM875, that selectively reduce PrP levels by intercepting a non-native conformer predicted by protein folding simulations. However, direct experimental evidence of complex formation and characterization of such an interaction at the structural level remains elusive.

Here, native mass spectrometry (nMS) and complementary biophysical approaches are combined to investigate the conformational landscape of the PrP folded domain and its interaction with SM875. nMS shows multiple coexisting conformational states, including compact, partially folded, and extended forms. A specific 1:1 PrP–SM875 complex is detected upon ligand addition, facilitated by slightly denaturing conditions and preferentially occurring on the protein in a compact state. Measurements at variable incubation time indicate a slow association process, suggesting that conformational fluctuations are required to access binding-competent intermediates. Fluorescence-based competition assays further support a selective interaction of SM875 with non-native PrP conformers, accumulating under partially denaturing conditions. Moreover, refolding experiments show that SM875 perturbs the recovery of the native state, irreversibly redirecting the conformational dynamics toward largely unfolded conformational ensembles. Our results provide direct experimental evidence that SM875 targets specific, non-native conformational states within the PrP folding landscape. These findings support the pharmacological paradigm of targeting folding intermediates.

**Graphical abstract:** 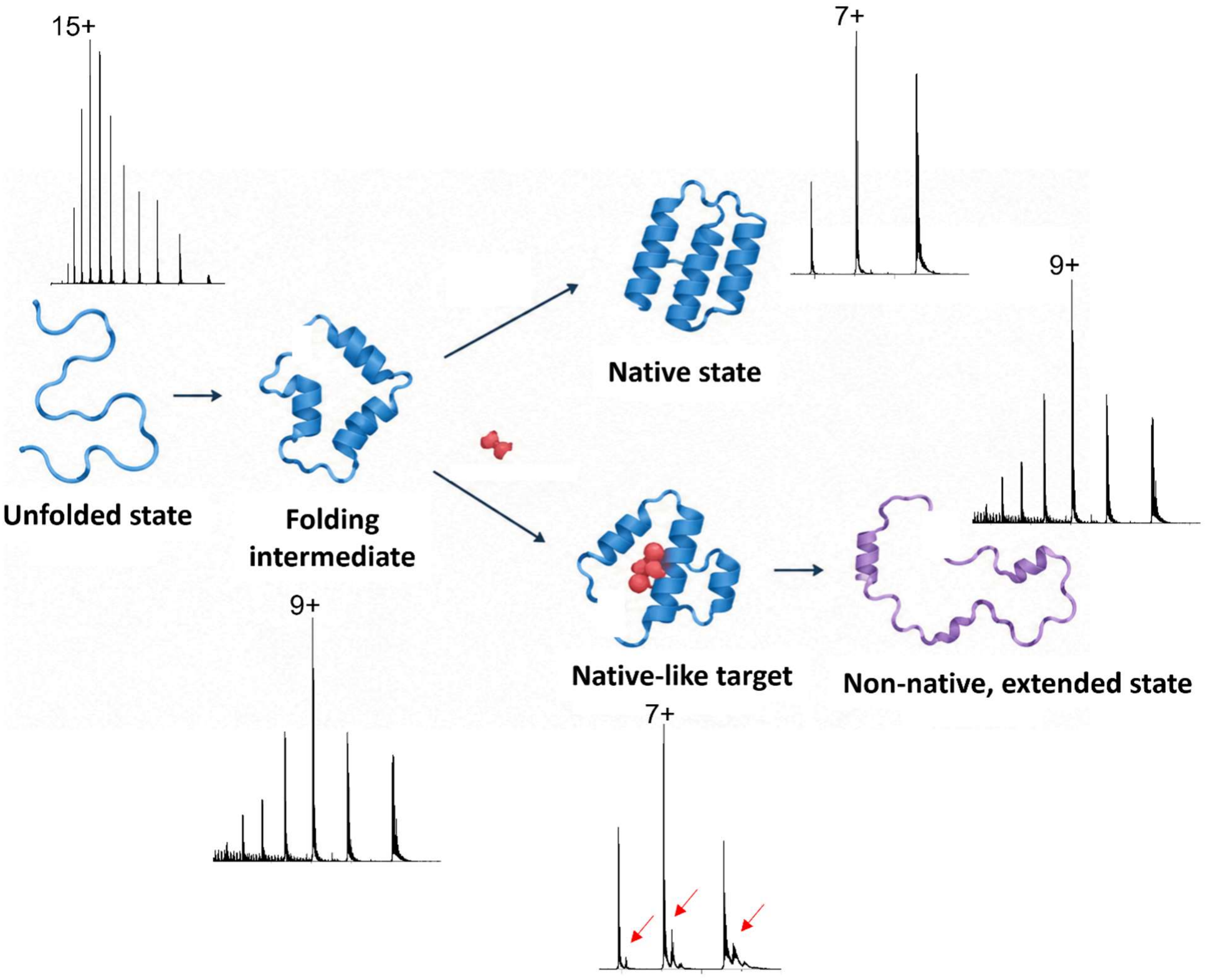

## Introduction

Protein homeostasis (proteostasis) is a tightly regulated process that integrates protein synthesis, folding, trafficking, and degradation to ensure proper cellular function.(1, 2) Disruption of proteostasis is a hallmark of a number of human diseases, particularly neurodegenerative disorders characterized by the accumulation of misfolded protein species.(3) Among these, prion diseases represent a paradigmatic example, where the conformational conversion of the cellular prion protein (PrP) into a pathogenic, self-propagating form leads to fatal neurodegeneration.(4–6) Despite extensive efforts, effective therapeutic strategies targeting PrP remain elusive, partly due to the intrinsic difficulty of identifying ligands for its native conformation.(7, 8)

Recent advances in computational and biophysical approaches have enabled the simulation of protein folding pathways at atomistic resolution, predicting the presence of transient intermediate states that are not accessible to X-ray crystallography and nuclear magnetic resonance (NMR) experiments nor to AI-based predictive algorithms.(9) These intermediates expose cryptic structural features, such as solvent-accessible hydrophobic patches, chemically-modifiable sites, or druggable pockets that are absent in the native fold.(10) Under re-folding conditions, the lifetime of these intermediates is relatively short (often in the millisecond scale), as the escape kinetics is determined by free-energy barriers. In a co-translational folding process, however, the lifetime of partially folded structures is dominated by the translation/elongation rate and can extend to the second time scale, thus enabling the interaction at relatively low ligand concentrations. Building on this concept, a novel drug-discovery paradigm, named Pharmacological Protein Inactivation by Folding Intermediate Targeting (PPI-FIT), has previously been proposed, aiming to selectively modulate protein levels by interacting with folding intermediates and promoting the formation of non-native structures that can be recognized by the cellular quality control systems, ultimately leading to protein degradation.(11) Application of this strategy to PrP has led to the identification of small molecules capable of selectively lowering protein levels in cellular systems without affecting transcription, supporting a post-translational mechanism of action.(11, 12) In particular, the compound SM875 has been shown to interact with non-native conformers of PrP in a stereoselective fashion, promoting their degradation *via* the autophagy–lysosomal pathway and inhibiting prion replication *in vitro*.(12) These findings highlight the functional relevance of folding intermediates as pharmacological targets and suggest that modulation of protein folding pathways may represent an unexplored layer of regulation of protein expression.(10) However, several fundamental questions remain to be addressed. In particular, direct physical evidence of the protein-ligand complex is still lacking. Furthermore, the structural dynamics of the chain following the interaction of partially folded PrP with its ligand cannot be elucidated using biochemical experiments, nor can be simulated by employing the enhanced sampling algorithms used to predict the folding pathway. It is, therefore, unclear whether the interaction with the ligand yields the stabilization of the folding intermediate (thus enhancing its equilibrium population relative to that of the native state) or it, rather, triggers a complete rerouting of the conformational dynamics toward otherwise kinetically inaccessible unfolded structures, which may be prone to aggregation.

Native mass spectrometry (nMS) offers a powerful approach to directly probe the conformational landscape of proteins and their interactions with ligands under near-physiological conditions.(13) By resolving coexisting conformational states and monitoring their interconversion, nMS provides unique insights into the structural heterogeneity and dynamics of protein folding intermediates.(14) Here, we employ nMS, complemented by orthogonal biophysical techniques, to characterize the conformational ensemble of PrP and to investigate its interaction with SM875. Our results provide direct experimental evidence for specific binding of the ligand to non-native PrP conformers. We show that, when this interaction occurs during a refolding process, the chain is driven toward a different conformational ensemble, preventing the attainment of the native state. In this new conformational state, chains are largely unfolded and the interaction with the ligand is lost, possibly due to selective depletion by misfolding and aggregation of the complex. This body of results sheds light on the mechanistic basis of designing folding-interfering degraders as a strategy for effective protein suppression.

## Results

### PrP conformational properties by nMS

Pure preparations of the mouse PrP globular domain (here referred to as PrP) have been subjected to nMS, in order to assess the conformational species populated under different experimental conditions (**Figure 1**). Mass deconvolution of the nMS spectra indicates an average molecular experimental mass of 15,824.4 (± 0.5) Da, in agreement with the theoretical molecular mass of the fragment containing one disulfide bridge (15,824.57 Da). The PrP sequence has also been confirmed by electron-transfer dissociation (ETD) and tandem MS analysis (**Figure S1**), with a sequence coverage of ∼62%. Under non-denaturing conditions (Figure 1A), the charge-state distribution (CSD) of the nMS spectrum highlights the presence of a dominant component of compact conformations (centered on the 7+ ion). These compact species can in fact correspond to the native conformation of the globular domain and closely related partially unfolded conformers. Additionally, a minor component centered on the 9+/10+ ions is detected, in accordance with data reported in the literature.(15) This component seems to represent a quite broad ensemble of folding intermediates. Multi-Gaussian fit shows that ∼80% of the PrP population corresponds to the compact component under non-denaturing conditions (Figure 1D). The empirical relationship between the solvent-accessible surface area (SASA) and the average charge state acquired by electrospray ionization (ESI),(16) yields a SASA of (52 ± 2) nm^2^ for PrP in the compact conformation and (84 ± 5) nm^2^ for the partially unfolded form. The addition of organic solvents promotes protein denaturation, with accumulation of the 9+/10+ ions. Figure 1B shows a representative spectrum in 50% acetonitrile. Deconvolution and quantitation of the conformational components by gaussian fitting (Figure 1E) shows a ∼3-fold increase of the component centered on the 9+ charge state under this condition. Further denaturation by the addition of 0.1% formic acid (Figure 1C, F) leads to almost complete unfolding, with most of the protein in an extended conformation (component centered on the 15+ ion) and a residual, minor population (∼25%) in the 9+/10+ intermediate. Thus, CSD analysis identifies three major equilibrium conformational components, which are referred here to as compact, intermediate and denatured.

**Figure 1.**
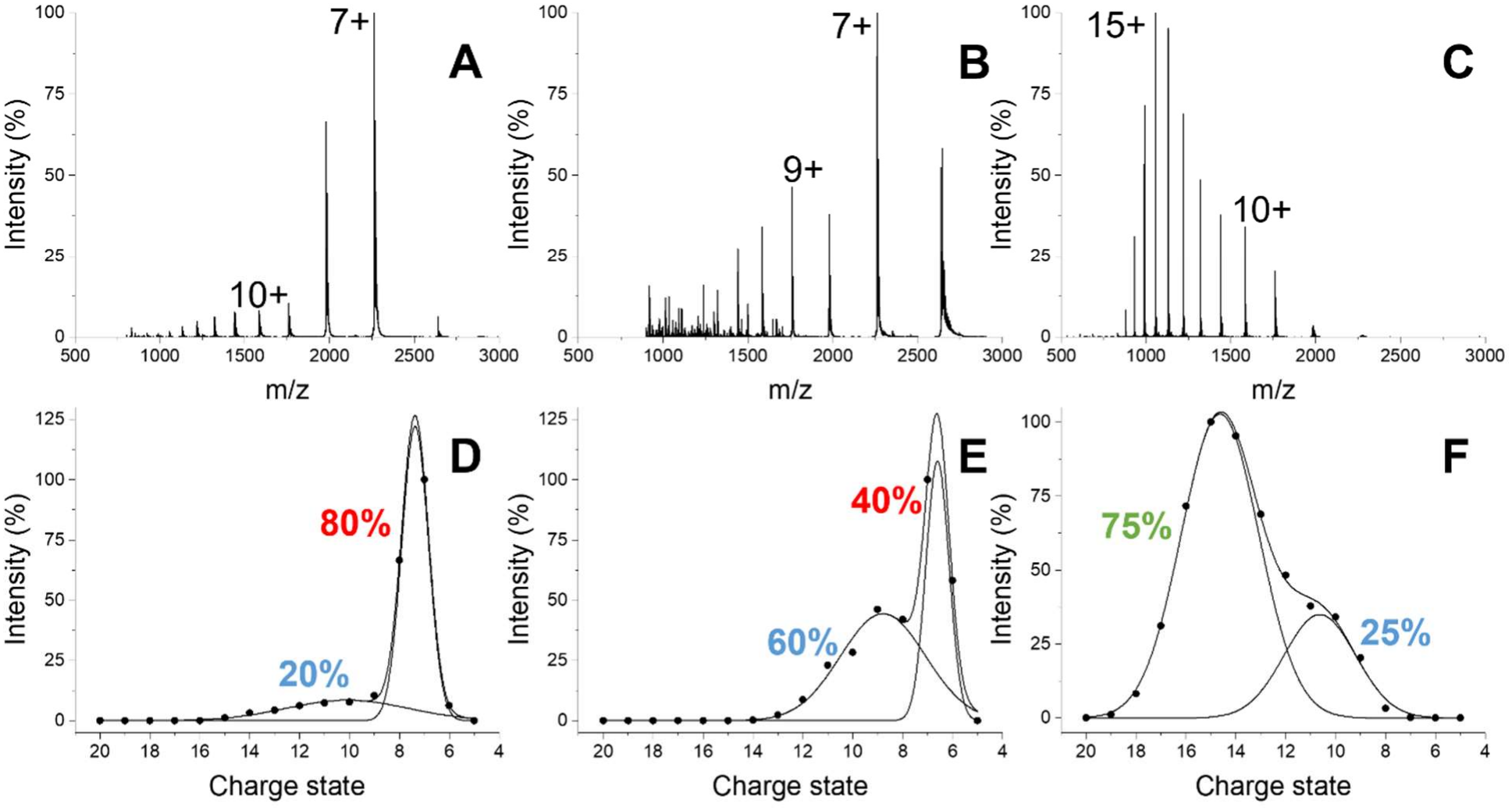
PrP conformational properties by nMS. Representative nMS spectra (A-C) and multi-Gaussian fitting (D-F) of 10 µM PrP analyzed by direct infusion at room temperature in 10 mM ammonium acetate pH 5 (A, D); 50% acetonitrile (B, E); 50% acetonitrile, 0.1% formic acid (C, F). In A-C, the most intense peak of each conformational component is labeled by the corresponding charge state. In D-F, each species is labeled by the corresponding percentual amount.

### PrP - SM875 interaction under non-denaturing conditions by nMS

We sought to investigate the interaction of PrP with SM875 under conformational equilibrium. To this end, we incubated PrP with SM875 under the same experimental conditions as in Figure 1, and analyzed by nMS at different timepoints during a static incubation at room temperature in the presence of 50% acetonitrile. The nMS spectra obtained (**Figure 2**) at increasing time of preincubation at room temperature (Figure 2A-C) show the appearance of additional peaks relative to the protein peaks analyzed above (Figure 1B), suggesting the formation of supramolecular complexes. These signals accumulate slowly under these conditions, on the minute-hour time scale. The experimental molecular mass for this new species is 16,237.5 Da, compatible with a 1:1 interaction between PrP (15,824.4 Da) and SM875 (413 Da, **Figure S2**). These signals are much less intense in the absence of acetonitrile (∼ 3-fold decrease in the maximal binding observed, data not shown), suggesting that destabilization of the folded structure facilitates binding.

**Figure 2.**
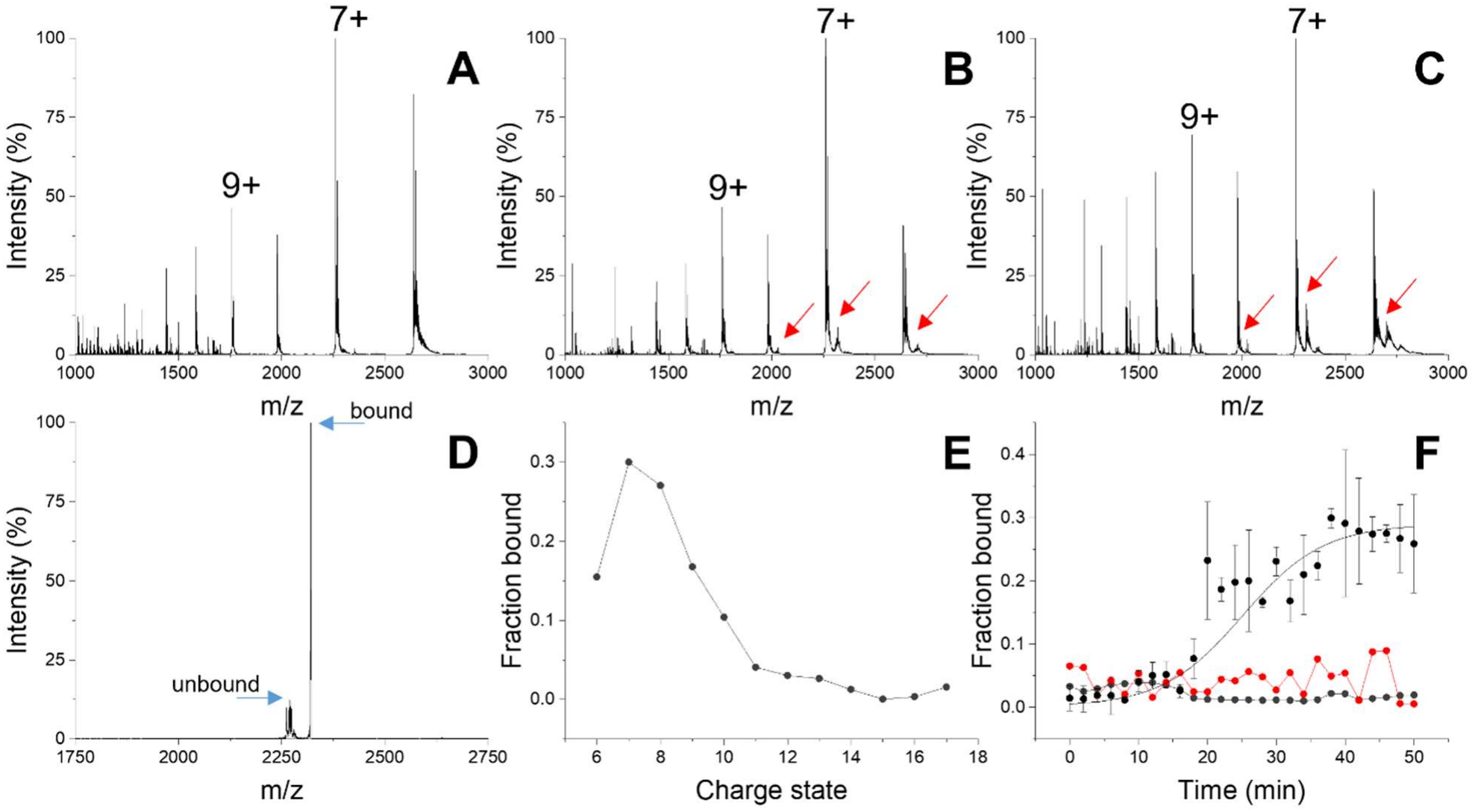
PrP-SM875 binding by nMS. Representative nMS spectra of a mixture of 10 µM PrP and 10 µM SM875, upon increasing time of incubation in 50% acetonitrile at room temperature: 0 min (A), 25 min (B), 50 min (C). Red arrows indicate the position of the peaks corresponding to the 1:1 PrP-SM875 complex. (D) CID spectrum of the 7+ peak of the 1:1 complex (bound), leading to the generation of free PrP (unbound). (E) Conformational selectivity of the PrP-SM875 interaction, indicated as the fraction of bound protein *vs.* charge state extracted from the data reported in panel C (F) Fraction of protein bound to the ligand as a function of preincubation time, monitored by nMS for the following complexes: PrP-SM875 (black), Lyz-SM875 (gray) and PrP-NI112 (red). The ligand stock solutions were diluted into the protein samples, resulting in a final concentration of DMSO of 2% in all the samples. The black line corresponds to the fitting by Boltzmann sigmoid curve on the average values over three experimental repetitions (error bars represent standard deviation).

In order to confirm that these new signals correspond to the PrP-SM875 complex, collision-induced dissociation (CID) at low energy has been performed on the 7+ peak of the putative complex (Figure 2D) to achieve dissociation without fragmentation. The formation of the 7+ ion corresponding to unbound PrP (15,8244 Da) confirms that the parent ion is a PrP-SM875 complex. The ligand dissociates as a neutral species, as indicated by the same charge exhibited by the parent and product ions, and the lack of signal of the free ligand in the MS/MS spectrum (data not shown).

Conformational effects have been explored by CSD analysis. The comparison of the CSDs obtained for the free and bound PrP forms (**Figure S3**) shows that SM875 preferentially interacts with the compact conformational species of PrP (centered on the 7+ ion), and has lower affinity for the denatured and intermediate states of the protein. The conformational selectivity is illustrated in Figure 2E as the fraction of protein bound for each charge state. A similar conformational selectivity of SM875 for the compact component has been observed also when reshaping the conformational ensemble by harsher experimental conditions, although with lower extent of binding (**Figure S4**). These data indicate that SM875 targets a protein state of native-like compactness that accumulates under mildly denaturing conditions. Furthermore, the time course of complex formation is slow relative to the experimental timescale, suggesting that PrP conformational fluctuations play a crucial role in the promotion of the complex assembly. These results corroborate the hypothesis at the basis of the PPI-FIT, which had guided the design of SM875.

The specificity of the PrP-SM875 interaction has been assessed by monitoring complex formation over a 50-min time course, comparing incubation of SM875 with PrP and with lysozyme (Lyz), a model protein with similar molecular weight to PrP. In this negative-control system, no significant binding is detected under the same experimental conditions employed for PrP (Figure 2F and **Figure S5A**), consistent with a specific interaction between PrP and SM875. As an additional negative-control system, the inactive structural analog NI112 was tested to further validate the role of specific PrP binding in SM875 mechanism. NI112 differs from SM875 by replacement of the guaiacol moiety with a *para*-brominated phenyl ring at position 4 of the bicyclic scaffold. Docking studies were initially performed to support the inability of NI112 to interact with the PrP folding intermediate (**Figure 3**). The docking protocol on SM875 successfully reproduces the previously reported binding mode, positioning the guaiacol moiety within the binding pocket of the PrP folding intermediate (Figure 3A).(12) In this configuration, the guaiacol ring engages in π–π stacking interactions with Tyr157 and Phe198, while the *para*-hydroxyl group forms a hydrogen bond with the backbone of Arg156 (Figure 3B). In contrast, application of the same docking protocol to NI112 reveals a markedly different behavior, with the compound preferentially adopting orientations outside the binding pocket (Figure 3C). These findings indicate that the identity of the substituent at position 4 of the central bicyclic scaffold critically influences binding: while the guaiacol moiety of SM875 effectively occupies the target pocket through key polar and aromatic interactions, the *para*-bromophenyl moiety in NI112 is incompatible with productive binding, providing structural evidence for NI112 being a non-active analog of SM875. As shown in Figure 2F and **Figure S5B**, this reciprocal, negative-control system fails to produce significant signals of supramolecular complexes, corroborating the hypothesis of specific PrP targeting by SM875.

**Figure 3.**
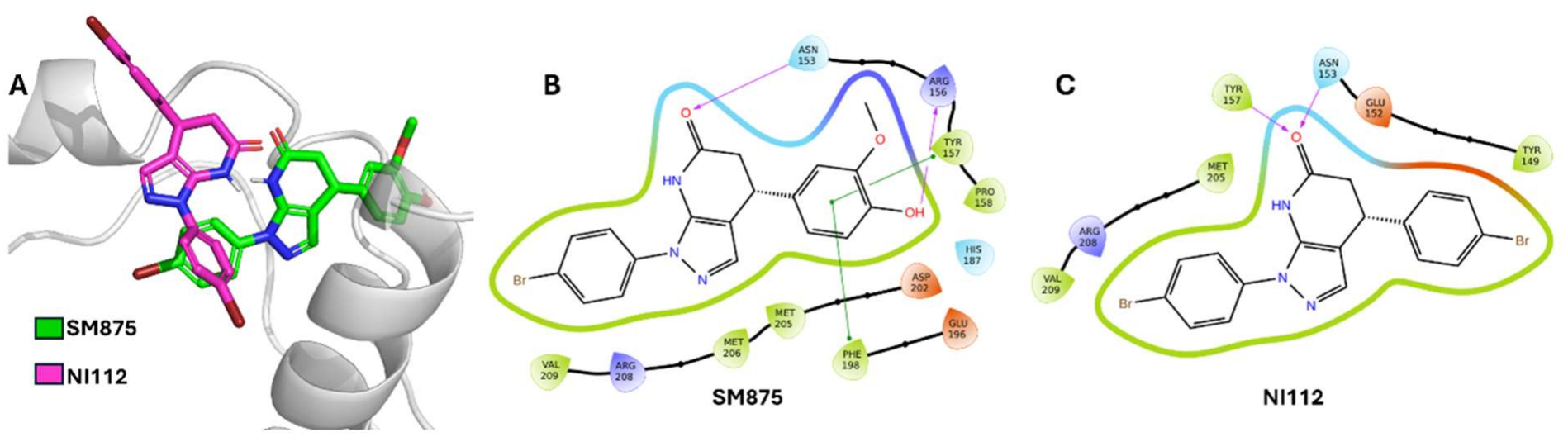
Molecular docking analysis of (R)-SM875 and (R)-NI112 within the PrP folding intermediate. (A) Predicted binding mode of SM875 within the folding-intermediate binding pocket. (B) Computed ligand–protein interactions for SM875. (C) Computed ligand–protein interactions for NI112.

The data reported in Figure 2 also show that the conformer targeted by the drug is too native-like to be distinctly detected by CSD analysis. This hypothesis is supported by computational simulations generating accurate, average SASA values for the native PrP and the intermediate PrP states targeted by the design process. We corroborated this interpretation by performing all-atom molecular dynamics (MD) simulations to theoretically estimate the SASA for the whole PrP protein and its druggable pocket in the native state and in its partially unfolded state, which was discovered by refolding simulations.(11) This state contains the pocket used to select the SM875 molecule through a drug screening campaign. To enhance the sampling of these two states, we resorted to Replica Exchange Molecular Dynamics (REMD)(17, 18) — details are provided in Methods —. In particular, we ran two independent REMD simulations: one initiated from the solution native structure, and one from the partially unfolded structure discovered in refolding simulations. In **Figure 4**, we report the (local) potential of mean-force G(Q, RMDS), obtained by projecting the lowest-temperature REMD trajectories of these two simulations onto the plane selected by the Root-Mean-Square-Distance (RMSD) from the NMR native structure and the fraction of native contacts, Q. From the results of these simulations, we identified the native state with the region RMSD < 0.40 nm and Q > 0.70, and the partially unfolded state with the region 0.50 < RMSD < 0.90 nm and 0.5 < Q < 0.8 (Figure 4A). For each of such states, we computed the SASA of the entire protein and of its druggable pocket, identified previously.(11) The results reported in Figure 4B show that the SASA of the whole protein in the partially unfolded state does not significantly differ from that in the native state, in agreement with experimental results in thermodynamic conditions. On the other hand, the binding pocket for SM875 is substantially different in the two states, suggesting that the formation of supramolecular complex is only possible in the partially unfolded structure.

**Figure 4.**
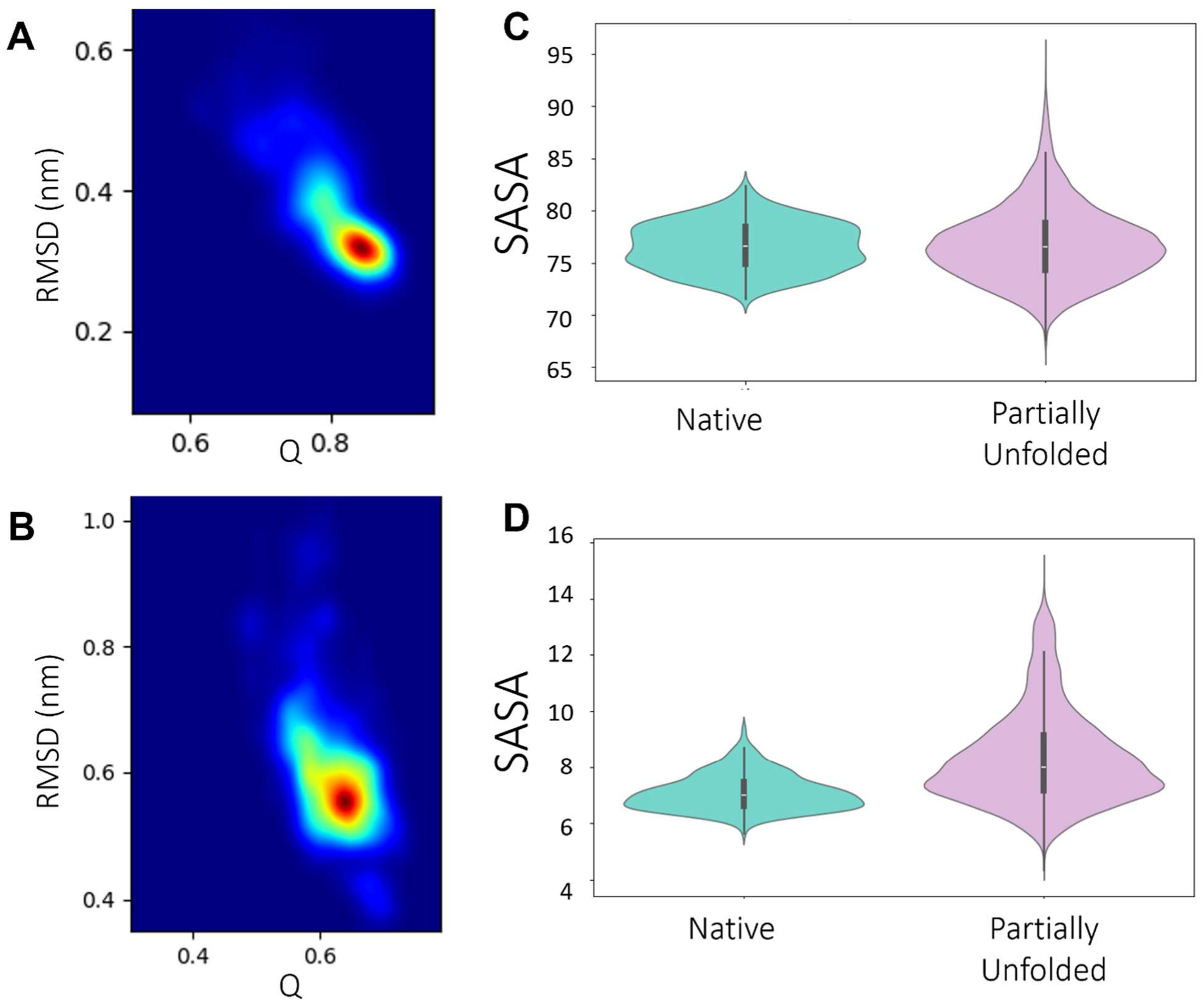
Results of replica-exchange molecular dynamics (REMD) simulations used to estimate the solvent-accessible surface area (SASA). (A, B) Frequency histograms of REMD trajectories projected onto the plane defined by the RMSD from the native NMR structure and the fraction of native contacts, *Q*. Simulations initiated from the partially unfolded state (B) remain confined to a region characterized by lower *Q* values and higher RMSD relative to simulations initiated from the native structure (A), hereby suggesting metastability. (C,D) SASA distributions for the entire protein (C) and for the SM875 binding pocket (D) in the native and the partially unfolded states estimated from the same REMD simulations. The partially unfolded and native states exhibit comparable SASA values, consistent with ion-spray experimental measurements.

### PrP - SM875 interaction under non-denaturing conditions by ANS fluorescence

Fluorescence has been employed, as an in-solution method, complementary to nMS, to further characterize the interaction of PrP with SM875. The small molecule 8-Anilinonaphthalene-1-sulfonic acid (ANS) is a well-known extrinsic fluorescence probe, which enhances its emission yield upon the interaction with protein hydrophobic structures.(19) Although a high ANS:PrP concentration ratio is known to induce protein aggregation,(20) a set of conditions could be identified here to monitor in-solution PrP-ANS interaction by titration experiments (**Figure 5**). Fluorescence emission spectra upon excitation at 280 nm in the presence of increasing ANS concentrations (Figure 5A) show the appearance of the ANS emission band (∼475 nm), indicating the interaction of the protein with the fluorescent probe. The concomitant decrease of the protein emission band (∼350 nm) likely results from FRET mechanisms or combined static and dynamic quenching phenomena.(21) PrP-ANS interaction has been exploited to perform binding competition experiments with SM875, in order to study its interaction properties with the protein. Under non-denaturing conditions (Figure 5B) the presence of SM875 does not significantly affect the binding properties of PrP for the fluorescence probe, indicating that native conformers have only minor interactions (if any) with SM875 that are not detectable by this experimental setup. On the other hand, under partially denaturing conditions (Figure 5C), SM875 induces a strong change in the apparent affinity of PrP for ANS, likely resulting from direct competition for the binding site and/or static quenching of the fluorescence probe. Therefore, perturbation of the PrP native structural ensemble is required to accumulate the species competent for SM875 binding, in agreement with nMS results.

**Figure 5.**
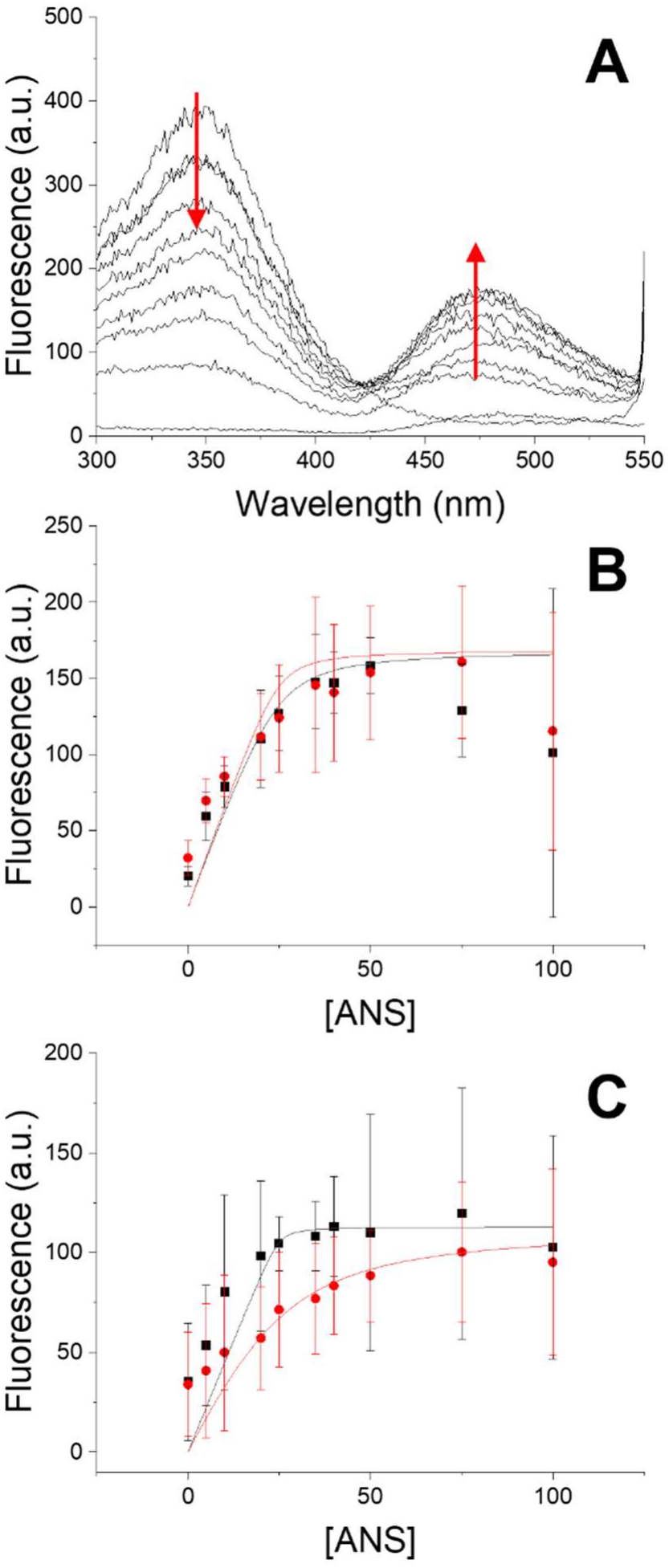
PrP-SM875 binding by ANS fluorescence. (A) Emission spectra upon excitation at 280 nm of 25 µM PrP in 10 mM ammonium acetate pH 5 in the presence of variable concentrations of ANS (0-100 µM). Red arrows indicate the direction of spectral changes as a function of increasing ANS concentrations, for the peaks corresponding to PrP intrinsic emission (∼350 nm) and PrP-ANS complex (∼475 nm). (B-C) PrP-ANS binding curves in the absence (black) or presence (red) of 25 µM SM875 for the samples containing 0% acetonitrile (B) and 50% acetonitrile (C). The final buffer contains 2% DMSO in both samples.

### PrP-SM875 interaction under refolding conditions

SM875 had been selected by *in silico* and *in vitro* screening procedures as a molecule that interferes with the PrP folding process. In order to gain information on the mechanism of this interference, the influence of SM875 on the refolding capability of PrP from completely denaturing conditions has been assessed by buffer-exchange followed by nMS (**Figure 6**). PrP has been unfolded by 15-min incubation in 8M urea, rapidly buffer exchanged to a refolding buffer (10 mM ammonium acetate pH 5) in the absence or presence of equimolar amounts of SM875, and finally injected into the mass spectrometer for nMS analysis. In the absence of SM875, more than half of the PrP molecules recover the CSD typical of the native state and centered on the 7+ charge state (Figure 6A and 6B), with an overlapping contribution of intermediate products (∼49%) centered on 9+. On the other hand, the presence of SM875 during refolding has a dramatic impact on the recovered population, with a major loss of the compact component from the nMS spectrum (∼29%) and accumulation of the intermediate component (∼ 71%) (Figure 6C and 6D). No peaks corresponding to the PrP-SM875 complex could be detected in these experiments. The signal of the free ligand from the low-mass region of the spectrum is reported in the inset of panel C. These results show that SM875 drastically interferes with a productive refolding process. The lack of signals corresponding to the complex could be interpreted by selective depletion of the bound species due to protein aggregation. The presence of the ligand during refolding under these conditions redirects the folding process toward the intermediate state, which, as shown above (Figure 2), is not competent for binding. It could be hypothesized that the folding equilibrium is associated here with an irreversible step of protein complexation into misfolded aggregates not detectable by nMS.

**Figure 6.**
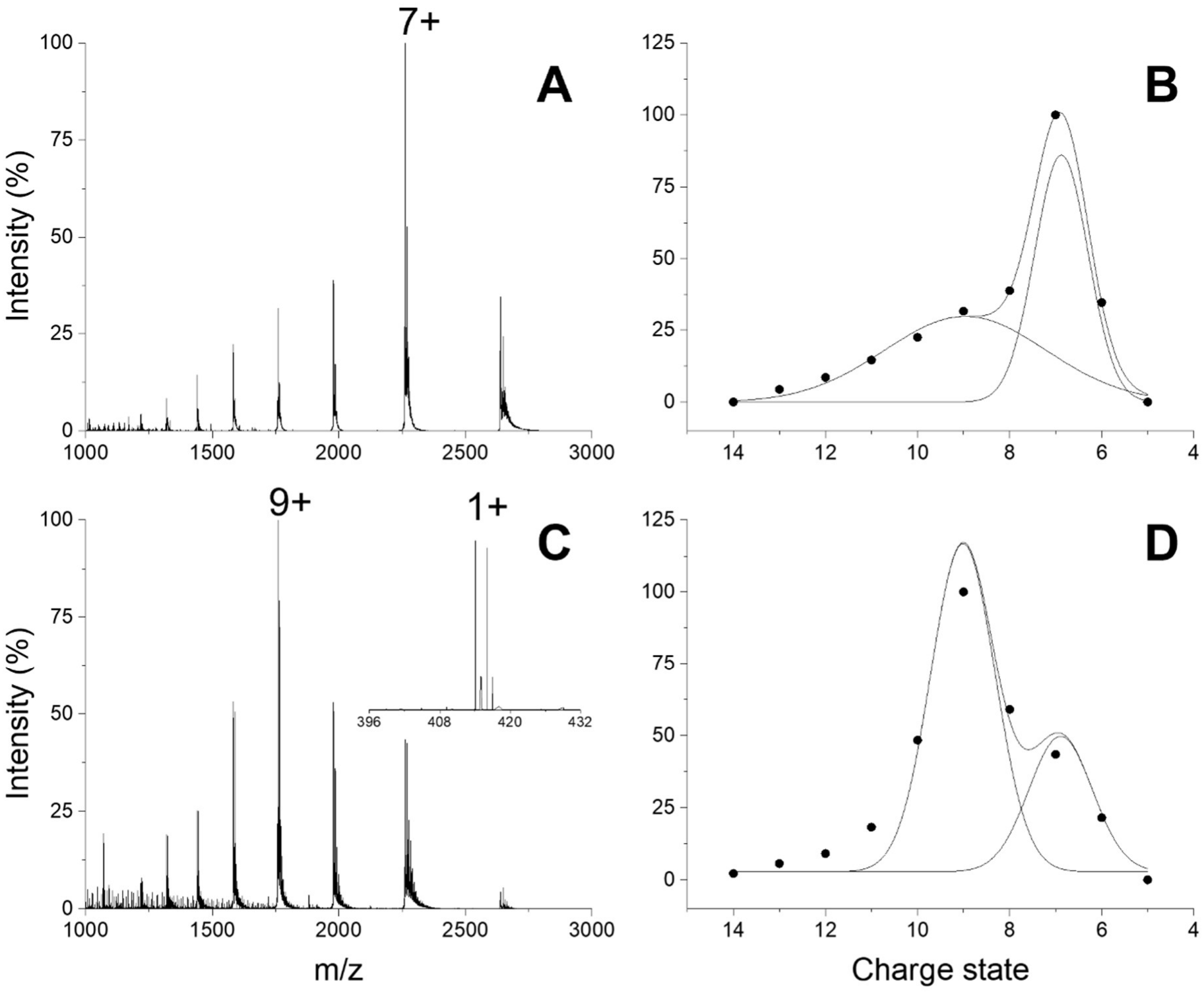
PrP refolding by nMS. Representative nMS spectra (A, C) and Gaussian fitting (B, D) of 10 µM PrP in 10 mM ammonium acetate pH 5, obtained after a buffer-exchange procedure from denaturing conditions (8 M urea), performed in the absence (A, B) or presence (C, D) of 10 µM SM875. The refolding buffer contains 2% DMSO in both samples. In panels A and C, the most intense peak is labeled by the corresponding charge state. The inset of panel C shows the signal of the free ligand from the low mass region of the spectrum.

## Discussion

In this study, we combined native mass spectrometry and complementary biophysical approaches to dissect the conformational landscape of the cellular prion protein (PrP) and to characterize its interaction with compound SM875, under non-denaturing, partially denaturing or renaturing conditions. Our results provide direct experimental evidence that, at equilibrium, PrP populates a heterogeneous ensemble of conformational states, including compact, intermediate, and denatured species, whose relative populations can be modulated by environmental conditions. Importantly, we show that SM875 binding is not uniform across this ensemble but displays marked conformational selectivity, preferentially targeting compact or near-native states.

The detection of a defined 1:1 PrP–SM875 complex by native MS, together with CID validation, provides direct evidence of protein-ligand interaction. The observed slow binding kinetics further suggests that ligand association is gated by conformational fluctuations, requiring the transient population of binding-competent states. These results collectively suggest that the interaction with SM875 occurs in a partially unfolded, meta-stable state, rather than in the fully native or fully unfolded state. The preferential binding to compact conformers, together with the lack of interaction with control proteins or inactive analogs, reinforces the idea that the ligand specifically recognizes a structurally defined state. This conclusion is further reinforced by the fluorescence-based competition experiments. Under partially denaturing conditions, SM875 significantly perturbs the interaction between PrP and ANS, indicating competition for hydrophobic regions that become exposed in non-native conformers.

Refolding experiments reveal that the interaction with SM875 interferes with the folding pathways. Indeed, the presence of SM875 during refolding prevents the recovery of the native conformational ensemble. These results imply that the interaction with the ligand irreversibly re-routes the chain toward a non-native conformational state. Indeed, MS experiments did not detect soluble complexes with SM875 in this state, and non-native population was observed to persist in the presence of the ligand over time intervals much longer than the characteristic PrP inverse refolding rate.(22) We hypothesize that the interaction with SM875 under refolding conditions occurs out-of-equilibrium and that the resulting state is stabilized by non-native interactions, which break ergodicity.

Taken together, these findings converge toward a model, in which the selective non-native interaction of PrP with SM875 during refolding reshapes the conformational landscape, with important implications for the PPI-FIT paradigm. A central concept of PPI-FIT is that small molecules can modulate protein levels by binding to folding intermediates and diverting the folding process toward degradation pathways.(10, 11) While previous studies have provided strong cellular and computational evidence supporting this mechanism, direct experimental characterization of the interaction at the level of conformational ensembles has remained limited. Here, nMS provides a unique window into this process, allowing the direct observation of ligand binding to specific conformational states and the quantification of their relative populations. The observed conformational selectivity and slow kinetics are fully consistent with a mechanism in which ligand binding occurs along the folding pathway, rather than on the native state, and requires access to transiently populated non-native states.

From a broader perspective, our results reinforce the emerging view that folding intermediates are not merely transient byproducts of the folding process, but structurally defined states that can be selectively targeted.

In the context of PrP, this is particularly relevant given the well-established role of non-native conformers in both physiological folding and pathological misfolding. By interacting with folding intermediates, small molecules such as SM875 may effectively reprogram the folding trajectory, either by promoting degradation or by preventing access to amyloidogenic states. This kinetic mode of action represents a conceptual departure from traditional pharmacological strategies, which typically target stable, native conformations.

An intriguing extension of this concept concerns the role of folding intermediates in post-translational regulation. Recent work has shown that a substantial fraction of phosphorylation sites in the human proteome are buried in the native state and therefore inaccessible to kinases, implying that they must become exposed in non-native conformations.(23) These so-called cryptic phosphosites are thought to be transiently solvent-accessible in folding intermediates, enabling regulatory modifications that cannot occur on the fully folded protein. This observation provides a striking parallel to the mechanism described here. Indeed, kinases can selectively act on intermediate states to regulate protein function or stability, as small molecules can exploit the same transient structural features to modulate protein fate. In this light, folding intermediates emerge as central nodes of regulation, where chemical modification and pharmacological intervention converge.

Overall, our study highlights the power of nMS to resolve protein conformational ensembles and to directly probe ligand interactions with transient states. By providing experimental evidence for conformationally selective binding of SM875 to PrP intermediates, our results strengthen the mechanistic basis of PPI-FIT and support its general applicability as a strategy to target otherwise undruggable proteins. Future integration of time-resolved MS, ion mobility, and computational modeling will further refine the structural characterization of these intermediates and facilitate the rational design of molecules that exploit the dynamic nature of protein folding landscapes.

## Experimental procedures

### Protein expression and purification

Recombinant mouse PrP (residues 112–230) was expressed in *Escherichia coli* Rosetta (DE3) cells transformed with the pOPIN E expression vector, as previously described.(24) The sequence of the subcloned fragment is: AHHHHHHSSGLEVLFQGPGGAGAAAAGAVVGGLGGYMLGSAMSRPMIHFGNDWEDRYYRENMYRYPNQVYYRPVDQYSNQNNFVHDCVNITIKQHTVTTTTKGENFTETDVKMMERVVEQMCVTQYQKESQAYYDGRRS.

Bacterial cultures were grown overnight in LB medium and subsequently expanded in minimal medium supplemented with glucose, NH₄Cl, MgSO₄, CaCl₂, thiamine, and biotin. Protein expression was induced by the addition of isopropyl β-D-1-thiogalactopyranoside (IPTG) and carried out overnight under constant agitation. Cells were harvested by centrifugation and lysed, and inclusion bodies containing PrP were isolated. The protein was solubilized in denaturing buffer (20 mM Tris-HCl, 0.5 M NaCl, 6 M guanidine·Cl, pH 8). Purification was performed by immobilized metal affinity chromatography using a HisTrap FF crude column (GE Healthcare). Elution was achieved with buffer containing 20 mM Tris·Cl, 0.5 M NaCl, 500 mM imidazole, and 2 M guanidine·Cl. The purified protein was refolded by dialysis against 20 mM sodium acetate buffer (pH 5), and insoluble aggregates were removed by centrifugation. Protein purity was assessed by SDS-PAGE, and proper folding was verified by circular dichroism spectroscopy. Protein concentration was determined by measuring absorbance at 280 nm. Final protein samples were concentrated using centrifugal filter devices and stored at −80 °C until use. All the experimental measurements were performed without removal of the H_6_ and 3C protease tags.

### Small molecule synthesis and purification

The molecule SM875 (=1-(4-bromophenyl)-4-(4-hydroxy-3-methoxyphenyl)-1,4,5,7-tetrahydro-6H-pyrazolo[3,4-b]pyridin-6-one) was synthesized following an optimized two-step synthetic sequence adapted from previously reported procedure(11). Briefly, the precursor 1-(4-bromophenyl)-1H-pyrazol-5-amine was prepared starting from 4-(bromophenyl)hydrazine through condensation with ethyl-2-cyano-3-ethoxyacrylate, followed by cyclization under basic conditions. The resulting product was then employed in a three-component reaction with 4-hydroxy-3-methoxybenzaldehyde and Meldrum’s acid under reflux in ethanol to yield SM875. The crude product was purified by column chromatography (silica gel, n-hexane/ethyl acetate 1:1), obtaining a white powder after solvent evaporation.(12) NI112 (=1,4-bis(4-bromophenyl)-1,4,5,7-tetrahydro-6H-pyrazolo[3,4-b]pyridin-6-one) was produced similarly, using the suitable aldehyde (unpublished results). Structural identity and purity were confirmed by nuclear magnetic resonance (¹H and ¹³C NMR) and high-resolution ESI-MS. The final compound was stored as a stock solution in dimethyl sulfoxide (DMSO) and diluted to the desired concentrations for experimental use.

### Native mass spectrometry (nMS)

The nMS experiments have been performed on an Orbitrap Fusion mass spectrometer (Thermo Fisher Scientific,Waltham, MA, USA). The samples have been injected at room temperature by a static nano-electrospray ion source, employing metal-coated borosilicate capillaries with a medium-length emitter tip of 1-µm internal diameter (Thermo Fisher Scientific, Waltham, MA, USA). The main instrumental parameters were set as follows: resolving power at *m/z* 200, 120,000; IRM pressure, 3 mTorr (intact protein mode); ion spray voltage, 1.1–1.2 kV; ion-transfer tube temperature, 275 °C; in-source fragmentation, 0-25 V; AGC target, 4 x 10^5^; maximum injection time, 100 ms. Tandem MS analysis was performed by ETD fragmentation (reaction time 20 ms, isolation width 0.5 *m/z*) or CID fragmentation (collision energy 30 V). Final spectra were obtained by averaging the signal over 30 s acquisition. Gaussian deconvolution was performed by the software OriginLab, converting the nMS spectra in relative-intensity *vs* charge-state plots and setting common baselines at zero. The relative amount of each conformational component was calculated as the normalized area under the corresponding Gaussian curve.

### ANS fluorescence

Fluorescence measurements were carried out on a Cary Eclipse instrument (Varian, Palo Alto, CA, USA) at 25 °C. The excitation wavelength was set at 374 nm to monitor ANS fluorescence in the emission range 400–600 nm and at 280 nm to monitor tryptophan and ANS fluorescence in the range 310–600 nm. After ANS addition, all the samples were incubated 30 min at 25 °C in the dark before measurements. The total volume added during the titrations was less than 10% of the initial volume. Final spectra were corrected for the dilution factor.

### Molecular Dynamics Simulations

REMD simulations were carried out using GROMACS 2024.4 compiled with multiprocessing support, using the Charmm36m force field(25) in TIP3p water. Simulations were performed starting from the native state of the structured domain of PrP (PDB code 1QLZ), after removing the disulfide bridge between residues 179 and 214. The partially denatured state was identified from the statistical analysis of an ensemble of protein folding pathways calculated with an enhanced path sampling scheme specifically designed for protein folding.(11, 26) After solvation the system was neutralized with a 0.1 molar concentration of sodium and chlorine ions. Then the system was energy minimized and equilibrated in the NVT and NPT ensembles.

To generate the temperature distribution for REMD we used the online tool introduced previously.(27) We noticed that this method tends to underestimate the exchange probability, at least in the conditions of software and force field we employed, therefore a desired exchange probability of 0.1 was sufficient to obtain an actual exchange probability around 0.2. We set a temperature range between 310 and 400 K, this produced 32 replicas. We then carried out the 200 ns long REMD simulation with 2 fs integration time step, in which exchanges were proposed every 1 ps.

We analyzed the trajectories using custom python scripts making use of the MDtraj and MDAnalysis packages. The observables we kept track of all the exchange dynamics of all replicas, the RMSD to the native structure, the fraction of native contacts Q and the solvent accessible surface area (SASA) of the lowest temperature replica. To estimate the potential of mean-force G(Q, RMSD) = -k_B_T ln(P(Q, RMSD)), where P(Q, RMSD) is a (local) equilibrium probability estimated from a frequency histogram of the REMD trajectory projected onto the Q-RMSD plane.

### Molecular Docking Simulations

Docking studies were performed using SeeSAR version 15.0 (BioSolveIT GmbH, Sankt Augustin, Germany). SM875 and NI112 were provided as SMILES. As previous studies show that the R enantiomer is the one responsible for SM875 activity,(12) docking calculations were carried out taking into consideration only this form. Since NI112 belongs to the same chemical family, the R configuration was also selected for this ligand. Protonation states and three-dimensional geometries were automatically generated upon ligand import into SeeSAR. The previously identified PrP folding-intermediate conformation was used as the protein model.(11) In line with that work, the binding site was manually defined by selecting the region delimited by residues 152, 153, 156, 157, 158, 187, 196, 197, 198, 202, 203, 205, 206, and 209. Docking calculations were carried out with the FlexX docking engine(28) implemented in SeeSAR using default settings, generating up to 10 poses for each ligand. All retained poses were rescored using the HYDE scoring function,(29) and the best-ranked pose for each compound was selected for visual inspection.

## Data availability

Data are to be shared upon request to

## Supporting information

This article contains supporting information.

## Funding and additional information

This work was supported by grants from Fondazione Telethon (GGP20043, GMR24T2072) to E.B. We acknowledge financial support under the National Recovery and Resilience Plan (NRRP), Mission 4, Component 2, Investment 1.1, Call for tender No. 104 published on 2.2.2022 by the Italian Ministry of University and Research (MUR), funded by the European Union, NextGenerationEU Project Title “A Cross-Disciplinary Study Integrating Molecular Simulations with Biophysical and Biochemical Experiments”, CUP H53D23000860006, Grant Assignment Decree No. 1064 adopted on 18.07.2023 by the Italian Ministry of Ministry of University and Research (MUR) to PF. E.B. and M.L.B. were also supported by the National Recovery and Resilience Plan (NRRP), Mission 4, Component 2, Investment 1.1, Call for tender No. 104 published on 2.2.2022 by the Italian Ministry of University and Research (MUR), funded by the European Union – NextGenerationEU – Project Title “Non-canonical small molecule degraders of the prion protein to treat neurodegenerative disorders”, – CUP E53D23009460006 (E.B.) and J53D23008780006 (M.L.B.) - Grant Assignment Decree No. 0001064 adopted on 18/07/2023 by the MUR.. JRR was supported by a grant from the Spanish National Research Agency (AEI), with participation of EU FEDER funds (Grant number: PID2020-117465GB-I00).

